# Firing rate of locus coeruleus neurons shapes the predictability of pupil dynamics

**DOI:** 10.64898/2026.11.30.770288

**Authors:** Marine Megemont, Marco Nigro, Sachiko Haga-Yamanaka, Martin M. Riccomagno, Hongdian Yang

## Abstract

Pupil diameter has been widely adopted as a non-invasive proxy for arousal and locus coeruleus (LC) activity in animal and human studies. However, the relationship between LC activity and pupil dynamics is not stationary, and pupil responses are associated with task- and behavioral-related events, raising the questions: What is the contribution of LC activity to moment-to-moment pupil dilations? And what accounts for the variability in the pupil-LC relationship? To address these questions, we trained mice to perform a tactile discrimination task while recording from genetically defined LC neurons with simultaneous pupil monitoring. Using multivariate regression analyses incorporating LC single-unit spiking activity and task-related variables, we showed that LC spiking made the largest unique contribution to pupil dilations. Next, we developed a systematic approach that allowed longitudinal tracking of individual LC neurons across multiple behavioral sessions. We discovered that neuronal identity primarily accounted for the variability in how well LC activity predicted pupil dynamics. We further identified firing rate as a key physiological determinant of this variability, revealing a nonlinear, inverted-U relationship between LC firing rate and the predictability of pupil dynamics. By identifying neuronal identity and firing rate as major determinants of the pupil-LC relationship, our study provides a physiological basis for the variability in this relationship and highlights an important consideration for studies that use pupillometry to infer the underlying neural activity.

## Introduction

Changes in pupil diameter have long been associated with physiological processes such as arousal, attention, and cognitive effort (e.g., ^1–3^). Studies have linked fluctuations in pupil diameter to the activity of locus coeruleus (LC) neurons (e.g., ^4–8^), the brain’s primary source of norepinephrine (NE). LC-NE plays a pivotal role in modulating brain states, sensory gain, and behavioral flexibility, and has been increasingly recognized as a key modulatory system influencing various aspects of perception and cognition^9–12^. Because of the small size and deep location in the brain, direct measurement of LC activity is challenging. Pupil diameter has thus become a widely adopted, non-invasive proxy for LC activity and NE release across species and experimental paradigms^13–16^. However, a growing body of research has shown that the relationship between LC activity and pupil size changes is not stationary, and that pupil responses are shaped by multiple factors aside from LC activity. For example, the pupil-LC relationship appears to vary over both short and long timescales^5,6,17^, and pupil size changes have been reported to reflect sensory stimuli, motor responses, and decision-making-related events^16,18–24^. Thus, two fundamental questions arise: What is the relative contribution of LC activity compared with other task-related variables to moment-to-moment pupil dilations, and what physiological mechanisms determine the variability in the pupil-LC relationship? Answering these questions is essential for using pupillometry to infer the underlying neural activity.

To this end, we trained mice to perform a tactile discrimination task while simultaneously recording pupil responses and spiking activity from genetically identified single LC-NE neurons. We first showed that LC spiking and pupil diameter were both strongly modulated by behavior. We then used multivariate regression to quantify the relative contributions of LC spiking and task-related variables, including sensory and behavioral events, to moment-to-moment pupil dilations. These analyses revealed that LC spiking made the largest unique contribution to pupil dynamics. However, despite this dominant contribution, the ability of LC activity to explain pupil dynamics varied substantially across recording sessions.

To determine the source of this variability, we developed a methodology to longitudinally track putatively identical single LC neurons across multiple recording sessions, allowing us to determine whether this variability arose from the identity of individual neurons or session-to-session fluctuations within the same neuron. We found that the identity of individual LC neurons primarily accounted for the variability in how well LC activity predicted pupil dynamics. We further showed that firing rate was a major physiological determinant of this variability. Together, these findings demonstrate that LC firing rate plays a key role in determining how reliably LC activity predicts pupil dilations, providing new mechanistic insight into the pupil-LC relationship.

## Results

We trained mice to perform a tactile discrimination task, similar to the paradigm described in previous work^26,27^. In brief, an auditory cue signaled the beginning of a trial, and mice were trained to lick to a Go stimulus delivered to one whisker field (e.g., the deflection of left C2 whisker) and to withhold licking to a NoGo stimulus delivered to the contralateral whisker field (e.g., the deflection of right C2 whisker, **Supp. Fig. 1**, Methods). Licking to the Go stimulus was scored as Hit, and failure to lick scored as Miss. Withholding licking to the NoGo stimulus was scored as Correct Rejection, while licking to the NoGo stimulus being considered as False Alarm. Licking in between the auditory tone and whisker stimulation would abort the current trial. We conditionally expressed ChR2 in NE-synthesizing neurons (crossing DBH-Cre to Ai32 mice. DBH: dopamine beta hydroxylase), and recorded spiking activity from optogenetically identified single LC-NE units with simultaneous pupil monitoring in task-performing mice^26,29^ (**Fig. 1a-c**).

**Figure 1.**
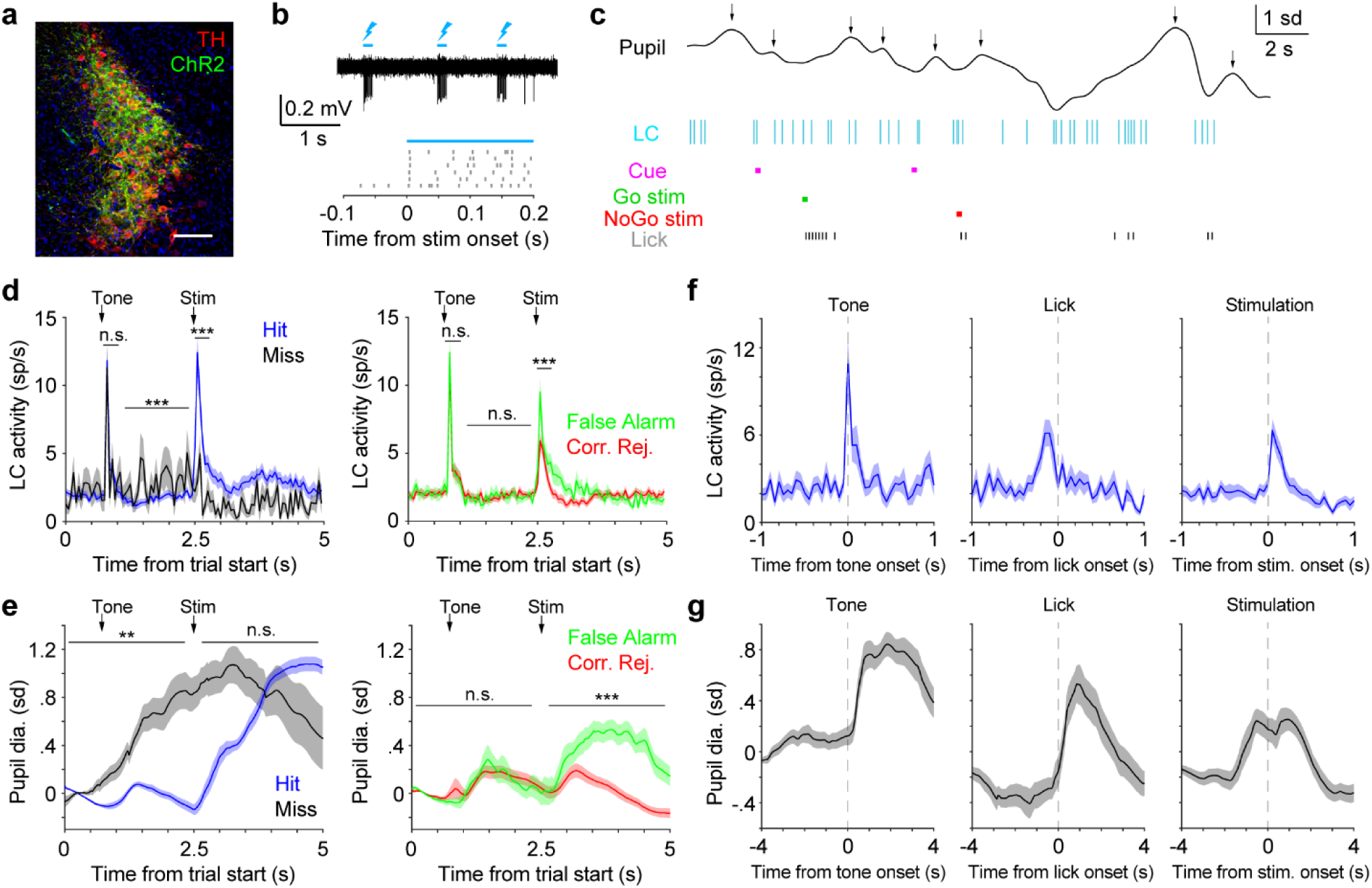
Behavioral modulation of LC and pupil responses. **(a)** ChR2 expression in the LC of a DBH-Cre;Ai32 mouse. TH: Tyrosine hydroxylase. Scalebar: 100 µm **(b)** Top: A ChR2-expressing LC neuron responding to optogenetic stimulation (lightning bolts). Bottom: Spike response (ticks) of an opto-tagged LC neuron aligned to stimulation onset. **(c)** Example simultaneously recorded pupil diameter, LC spiking, auditory cue, whisker stimulation and licking. Vertical arrows indicate detected pupil dilation events based on zero-crossing of pupil derivatives. **(d)** Trial-averaged LC spiking activity for Go trials (Left) and NoGo trials (Right). LC response to the auditory tone was quantified during a 0.3-s window starting at tone onset. LC baseline activity was quantified during a 1.2-s window ending at whisker stimulation onset. LC response to whisker stimulation was quantified during a 0.3-s window starting at stimulation onset. Hit vs Miss: Tone, 4.5 ± 0.5 vs. 4.3 ± 0.5 spikes/s, P = 0.68; Baseline, 1.7 ± 0.2 vs. 2.9 ± 0.5 spikes/s, P < 0.001; Whisker stimulation, 6.8 ± 0.6 vs. 2.4 ± 0.4 spikes/s, P < 0.001. CR vs. FA: Tone, 4.6 ± 0.5 vs. 4.7 ± 0.6 spikes/s, P = 0.60; Baseline, 1.8 ± 0.2 vs. 1.8 ± 0.3 spikes/s, P = 0.74; Whisker stimulation, 3.9 ± 0.4 vs. 5.4 ± 0.5 spikes/s, P < 0.001. **(e)** Trial-averaged pupil response for Go trials (Left) and NoGo trials (Right). Pupil response was quantified during a 2.4-s window ending at whisker stimulation and a 2.4-s window starting at whisker stimulation. Hit vs. Miss: Before, −0.02 ± 0.02 vs. 0.31 ± 0.07 s.d., P = 0.0036; After, 0.68 ± 0.04 vs. 0.62 ± 0.28 s.d., P = 0.71. CR vs. FA: Before, CR vs. FA, 0.07 ± 0.03 vs. 0.06 ± 0.05 s.d., P = 0.39; After, 0.01 ± 0.04 vs. 0.36 ± 0.08 s.d., P < 0.001. **(f)** Peri-event time histogram (PETH) of LC spiking aligned to the onset of the auditory tone, licking and whisker stimulation (Left to Right). **(g)** PETH of pupil dynamics aligned to the onset of the auditory tone, licking and whisker stimulation (Left to Right). Because whisker stimulation always occurred after the auditory tone in our task, the pre-zero peak in whisker stimulation-aligned pupil response corresponded to the preceding auditory tone, whereas the post-zero peak represented the response to whisker stimulation.

### Behavioral modulation of LC and pupil responses

First, we characterized how LC spiking activity varied across behavioral outcomes. On Go trials, LC neurons responded robustly to the auditory tone (quantified in a 0.3-s window following tone onset) regardless of whether mice licked (Hit) or withheld licking (Miss, 4.5 ± 0.5 vs. 4.3 ± 0.5 spikes/s, P = 0.68, **Fig. 1d** left). In contrast, LC baseline activity (quantified in a 1.2-s window between the tone and whisker stimulation) differentiated behavioral outcomes such that higher baseline firing was associated with Miss trials (Hit vs. Miss, 1.7 ± 0.2 vs. 2.9 ± 0.5 spikes/s, P < 0.001). After whisker stimulation, LC activity exhibited the opposite pattern (quantified in a 0.3-s window following stimulation onset), with stronger responses on Hit than Miss trials (Hit vs. Miss, 6.8 ± 0.6 vs. 2.4 ± 0.4 spikes/s, P < 0.001). During NoGo trials, neither LC response to the auditory tone nor its baseline activity differed between Correct Rejection (CR) and False Alarm (FA) trials (CR vs. FA: Tone, 4.6 ± 0.5 vs. 4.7 ± 0.6 spikes/s, P = 0.60; Baseline, 1.8 ± 0.2 vs. 1.8 ± 0.3 spikes/s, P = 0.74. **Fig. 1d** right). However, LC spiking following whisker stimulation was higher on False Alarm trials (CR vs. FA: 3.9 ± 0.4 vs. 5.4 ± 0.5 spikes/s, P < 0.001).

We next examined how pupil size changed across behavioral outcomes. Because pupil dynamics evolve on a much slower timescale than LC spiking (on the order of seconds rather than milliseconds^6,17^), we quantified pupil responses over extended time windows (2.4 s before and after whisker stimulation onset). Before whisker stimulation, pupil responses rose early and were larger on Miss than Hit trials (Hit vs. Miss, −0.02 ± 0.02 vs. 0.31 ± 0.07 s.d., P = 0.0036, **Fig. 1e** left), but did not differ between Correct Rejection and False Alarm (CR vs. FA, 0.07 ± 0.03 vs. 0.06 ± 0.05 s.d., P = 0.39, **Fig. 1e** right). After whisker stimulation, pupil responses exhibited distinct temporal trajectories between Hit and Miss trials, though their averages were comparable (0.68 ± 0.04 vs. 0.62 ± 0.28 s.d., P = 0.71). On NoGo trials, pupil size changes were significantly larger on FA than CR (CR vs. FA, 0.01 ± 0.04 vs. 0.36 ± 0.08 s.d., P < 0.001, **Fig. 1e** right). Thus, although LC spiking and pupil dynamics were both modulated by behavioral outcomes, their temporal profiles differed substantially, suggesting that pupil diameter does not simply mirror LC spiking during task performance.

How do LC spiking and pupil diameter respond to individual task events? We aligned neural activity and pupil responses to the onset of auditory tone, whisker stimulation, and licking. Because these events could occur in close temporal proximity during behavior, we restricted our analysis to temporally isolated events (e.g., licks not immediately preceded by whisker stimulation and whisker stimulation not immediately followed by licks. See Methods). Consistent with previous studies^6,32–34^, LC spiking responded rapidly to both the auditory tone and whisker stimulation and preceded licking (**Fig. 1f**). In contrast, pupil dilation lagged each of these events, with peak responses trailing the auditory tone, whisker stimulation, and licking (**Fig. 1g**). Because whisker stimulation always occurred after the auditory tone in our task, the pre-zero peak in whisker stimulation-aligned pupil responses corresponded to the preceding auditory tone, whereas the post-zero peak represented the response to whisker stimulation. These analyses establish that LC spiking and pupil diameter are both strongly modulated by task events, motivating a quantitative analysis of their relationship.

### The contribution of LC spiking to pupil dilation

Both LC spiking and pupil diameter exhibited prominent responses to task-related events (**Fig. 1d–g**). However, not all LC spiking activity or pupil dilations were obviously associated with these events (e.g., **Fig. 1c**), suggesting that task event-triggered responses captured only a subset of ongoing neural and pupil dynamics. To obtain a more comprehensive view of the relationship between LC activity and pupil size changes, we identified pupil dilation events based on zero-crossings of the pupil derivative (as in ^5,17^, Methods), rather than relying on predefined task events. We found that majority of task-related events occurred within the 4-s window preceding detected pupil dilations (93.5 ± 0.8% of auditory tone, 96.1 ± 1.0% of licking, and 94.0 ± 0.8% of whisker stimulation). However, a considerable fraction of the detected pupil dilations occurred without these immediately preceding events (peak pupil dilations without the presence of task-related events within the preceding 4-s window). Specifically, 44.6 ± 1.5% of pupil dilations were not preceded by auditory tone, 62.7 ± 0.9% not preceded by licking, 59.4 ± 1.7% not preceded by whisker stimulation, and 22.7 ± 1.3% not preceded by any of these task events. These observations indicate that the detected pupil dilations comprise both task-evoked and spontaneous fluctuations.

Next, we sought to quantify the relative contributions of LC spiking and task-related variables to moment-to-moment pupil dilations. To this end, we conducted multivariate regression analysis for each recording session, which incorporated regressors of LC single-unit spiking activity, auditory cue, whisker stimulation and lick response quantified within the 4-s window preceding each peak pupil dilation (Methods)^6,19,20,35,36^. The regression model including all regressors is hereafter referred to as the full model. The resulting goodness-of-fit (R²) quantifies model performance, defined as the fraction of moment-to-moment variance in pupil dilation events explained by the model. In later analyses, we introduce model generalization, defined as the fraction of moment-to-moment variance explained when the regression model trained on one recording session is evaluated on a different recording session.

The full model explained a substantial amount of the moment-to-moment variance in pupil dynamics (R^2^: 0.33 (0.21, 0.43), median (Q1, Q3)), far exceeding the level of shuffled controls (0.01 (0.005, 0.014), P < 0.001, **Fig. 2a**). To further assess the contribution of individual regressors, we performed single-predictor analysis using only one regressor at a time^37^. Although all single-predictor models underperformed the full model (e.g., R^2^: full model vs. LC only, 0.33 (0.21, 0.43) vs. 0.22 (0.10, 0.33), P < 0.001), the model incorporating LC spikes explained more variance than all other regressors (**Fig. 2b**). Among task-related variables, whisker stimulation and licking explained more variance than the auditory cue.

**Figure 2.**
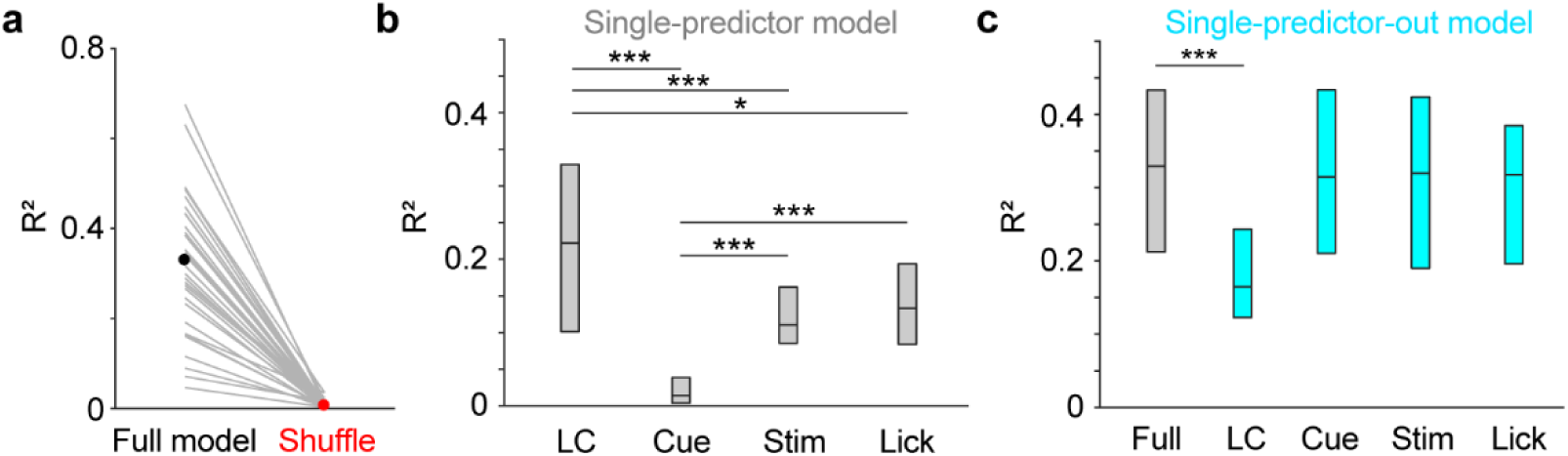
LC spiking contribution to pupil dilation.(a) Comparison of model performance (pupil variance explained, R^2^) in the full regression model and shuffled controls (shuffling pupil dilation events). Full vs. shuffle, 0.33 (0.21, 0.43) vs. 0.01 (0.005, 0.014), median (IQR), P < 0.001, signed rank = 528. Lines represent individual recordings. **(b)** Performance of single-predictor regression models incorporating a single regressor of LC spikes, auditory cue, whisker stimulation or licking. R^2^: LC – 0.22 (0.10, 0.33); cue – 0.014 (0.004, 0.039); whisker – 0.11 (0.09, 0.16); lick - 0.13 (0.08, 0.19). Paired comparison with Bonferroni correction: LC vs. cue, P < 0.001; LC vs. whisker, P = 0.002; LC vs. lick, P = 0.020; cue vs. stimulation, 6.4e-6; cue vs. lick, P < 0.001; stimulation vs. lick, P = 0.44. **(c)** Performance of single-predictor-out regression models removing a single regressor of LC spikes, auditory cue, whisker stimulation or licking. R^2^: full model - 0.33 (0.21, 0.43); removing LC – 0.16 (0.12, 0.24); removing cue – 0.31 (0.21, 0.43); removing stimulation – 0.32 (0.19, 0.42); removing lick - 0.32 (0.20, 0.38). Paired comparison with Bonferroni correction: LC vs. full, P < 0.001; LC vs. cue, P < 0.001; LC vs. stimulation, P < 0.001; LC vs. lick, P < 0.001. Comparisons between the full model and all other single-predictor-out models were not different.

To determine the unique contribution of each regressor, we conducted single-predictor-out analysis by excluding one regressor at a time from the full model^37^. Only the removal of LC spikes significantly reduced the performance of the single-predictor-out model compared to the full model (Full vs. LC-out, 0.33 (0.21, 0.43) vs. 0.16 (0.12, 0.24), P < 0.001). In contrast, removing any other regressors had little effect on model performance (**Fig. 2c**). Together, these analyses demonstrate that LC activity makes the largest unique contribution to moment-to-moment pupil dilations among the examined regressors.

Despite the contribution of LC activity to pupil dilation, our results revealed substantial variability in the ability of the regression models to explain pupil dynamics (**Fig. 2a, b**). We therefore sought to identify the physiological factors underlying this variability.

### Longitudinal tracking of LC neurons

Understanding the source of this variability is critical for interpreting whether and how pupil dynamics reliably reflect LC activity and related cognitive/behavioral processes. Motivated by recent evidence for physiological heterogeneity among LC neurons (e.g., ^38–42^), we asked whether this variability reflects the identity of individual LC neurons (neuron-specific). Alternatively, it may reflect dynamic, session-to-session fluctuations in how well LC activity explains pupil fluctuations within the same neuron (session-specific). These competing hypotheses make distinct predictions about model generalization in predicting pupil dynamics across neurons and across recording sessions.

Specifically, we would evaluate model generalization by first training a regression model using data from one recording session and then testing its ability to predict pupil dilation events either 1) in a different recording session from the same neuron (intra-neuron generalization), or 2) in a recording session from a different LC neuron (cross-neuron generalization). If variability in model performance primarily reflects neuron-specific effects, intra-neuron generalization should outperform cross-neuron generalization. On the other hand, if variability primarily depends on session-to-session differences, the two analyses should have similar generalization ability. A prerequisite for testing these hypotheses is the ability to follow the same LC neuron across multiple recording sessions, which, to our knowledge, has been challenging to the field.

To enable these analyses, we developed a systematic approach to track putatively identical LC single units recorded across multiple sessions based on 1) consistent appearance on the same tetrode channel across sessions; 2) consistent response to optogenetic stimulation; 3) high waveform similarity across sessions, quantified by the Pearson correlation coefficient (PCC). To determine a statistical threshold for comparing waveform similarity, in each recording session we isolated a non-tagged unit (**Fig. 3a, b**) and generated a reference distribution of PCC between the waveforms of tagged and non-tagged units (**Fig. 3c, d**, Methods). We set a statistical cutoff of 99.5^th^ percentile of this reference distribution (PCC = 0.949, similar to ^43^) as the threshold to distinguish putatively identical units from putatively distinct units (**Fig. 3d**). Using this approach, we longitudinally tracked 8 putatively identical LC units across an average of 4 ± 1 sessions (**Fig. 3e**). 7 of these units were recorded during task performance with simultaneous pupil monitoring and were included in subsequent analyses.

**Figure 3.**
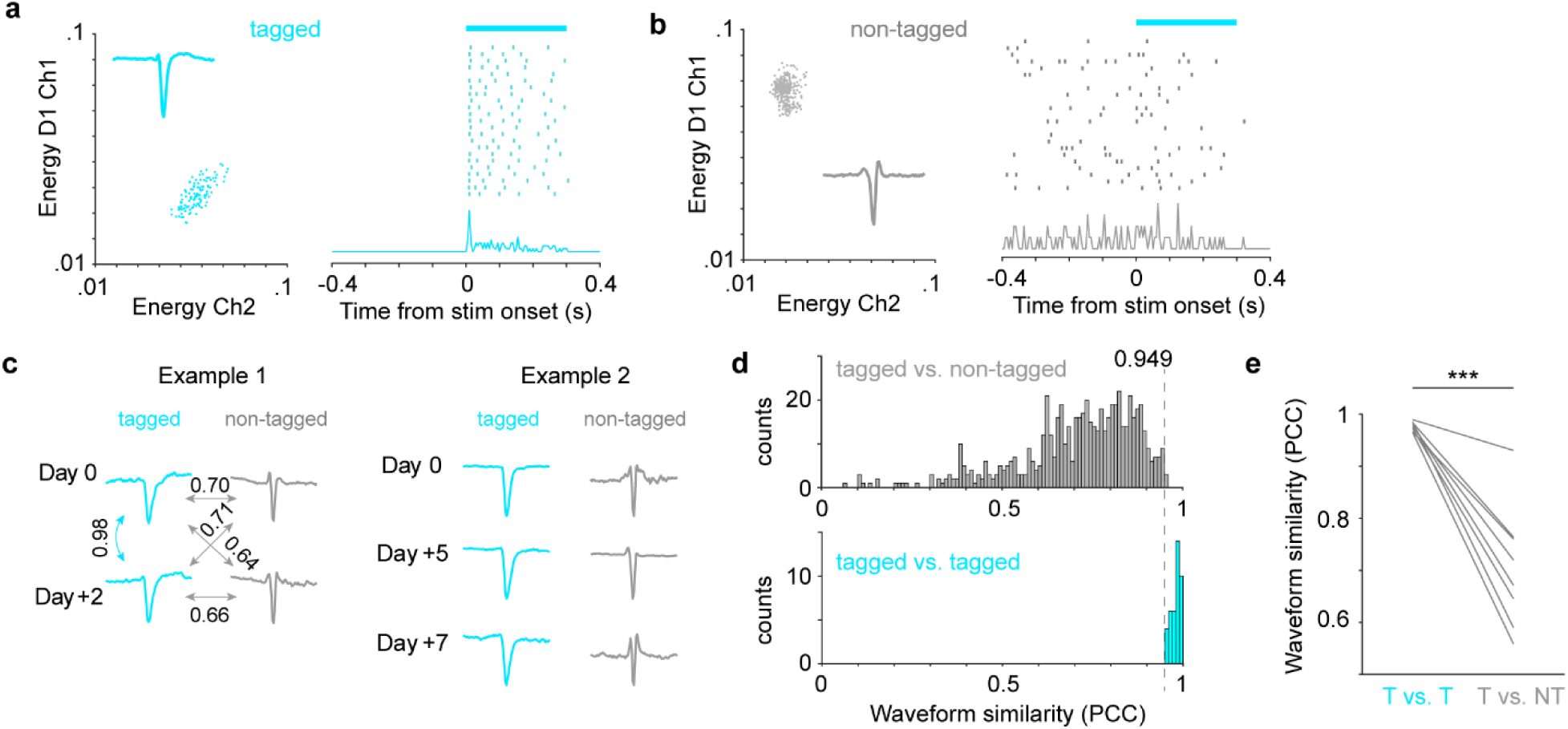
Longitudinal tracking of LC single units. **(a)** Left: Example spike waveform and sorting diagram of an opto-tagged unit under anesthesia. Right: Example spike responses (ticks) to optogenetic stimulation aligned to stimulation onset. Rows represent trials. PSTH is shown at the bottom. **(b)** Same layout as in (a), but for a non-tagged unit from the same recording. **(c)** Example waveforms across multiple sessions from two mice (example 1 and 2) showing the waveforms of a tagged unit (cyan) and a non-tagged unit (gray) in each session. In example 1, waveform similarity (measured as Pearson correlation coefficient, PCC) are also indicated. **(d)** Top: Histogram of waveform similarity between tagged and non-tagged units. We use 99.5 percentile of this reference distribution as the threshold (PCC = 0.949, dashed line) to determine putatively identical waveforms. Bottom: Histogram of waveform similarity between putatively identical LC units across sessions. **(e)** Average waveform similarity for each of the 8 putatively tracked units when comparing waveforms across sessions (tagged vs. tagged) or comparing with a non-tagged unit from the same session (tagged vs. non-tagged).

### Neuron-specific effects on model generalization

With longitudinally tracked LC units, we are now able to distinguish the competing hypotheses by evaluating model generalization across different LC neurons and across different sessions within the same neuron. Our analysis revealed that intra-neuron generalization outperformed cross-neuron generalization in predicting pupil dynamics (R^2^: Intra vs. cross, 0.08 (-0.05, 0.23) vs. -0.10 (-0.97, 0.10), P < 0.001, **Fig. 4a**). Majority of the intra-neuron generalizations yielded positive predictive performance (70.2% fits with R^2^ > 0), whereas only a minority of the cross-neuron generalizations yielded positive prediction (41.5%, P < 0.001, chi-square test). Negative R² indicates that model prediction is worse than a baseline model simply predicting the group mean. These findings support the neuron-specific hypothesis, suggesting that LC neuron identity substantially affects model generalization.

**Figure 4.**
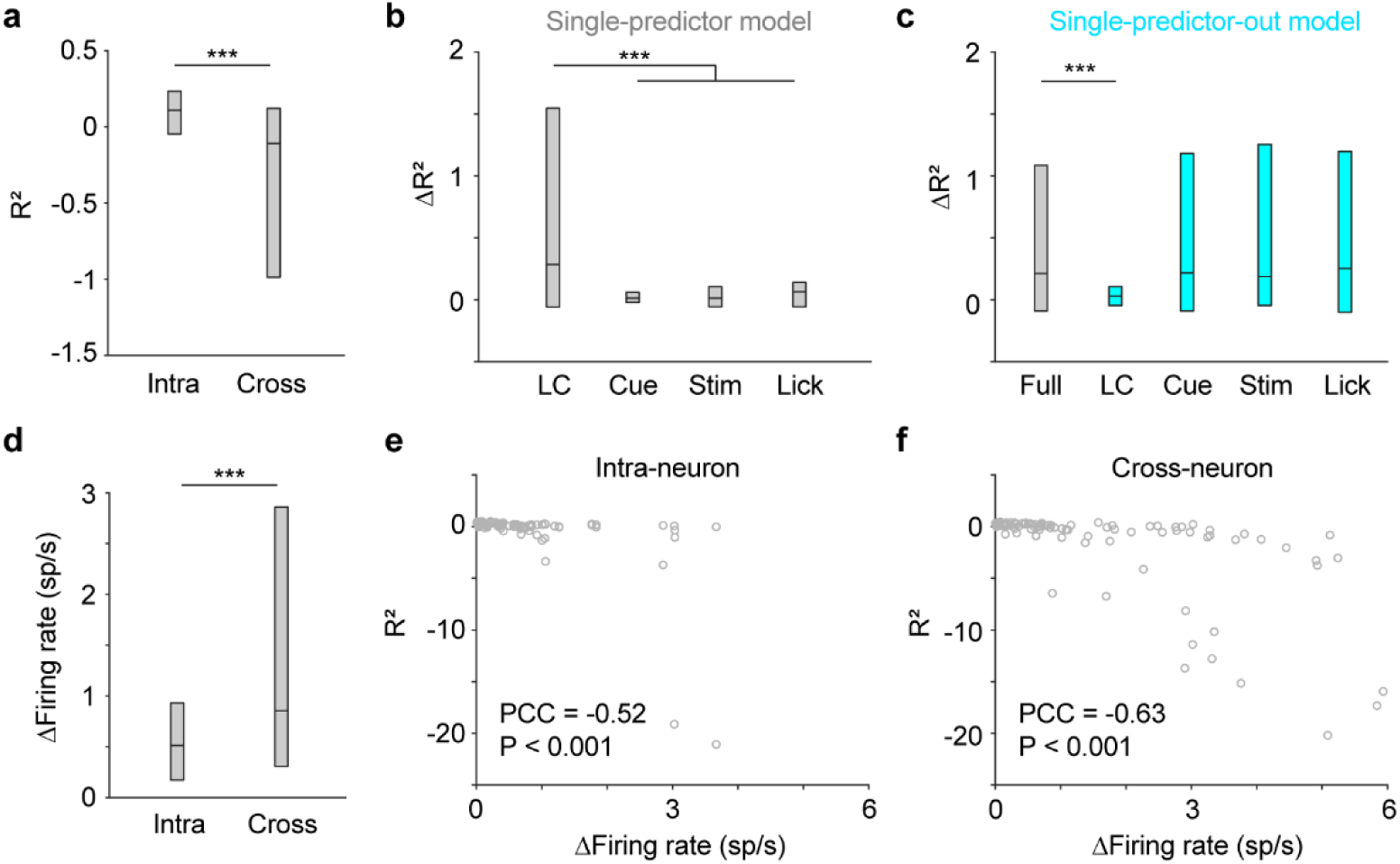
The cross-neuron analysis exhibits inferior generalization and larger firing rate difference. **(a)** Comparison of pupil variance explained by intra-neuron and cross-neuron generalizations. R^2^: Intra vs. cross, 0.08 (-0.05, 0.23) vs. -0.10 (-0.97, 0.10), P < 0.001. **(b)** Generalization differences between intra-neuron and cross-neuron single-predictor models incorporating the regressor of LC spikes, auditory cue, whisker stimulation or licking. ΔR^2^: LC – 0.28 (-0.05, 1.56); cue – 0.015 (- 0.014, 0.055); stimulation – 0.012 (-0.055, 0.073); lick – 0.049 (-0.051, 0.11). Paired comparison with Bonferroni correction: LC vs. cue, P < 0.001; LC vs. stimulation, P < 0.001; LC vs. lick, P < 0.001. All other paired comparisons are not different. **(c)** Generalization difference between intra-neuron and cross-neuron models removing a single regressor of LC spikes, auditory cue, whisker stimulation or licking. ΔR^2^: full model – 0.20 (-0.09, 1.09); removing LC – 0.02 (-0.05, 0.10); removing cue – 0.21 (-0.08, 1.15); removing stimulation – 0.18 (-0.05, 1.26); removing lick – 0.25 (-0.10, 1.18). Pairwise comparison with Bonferroni correction: LC vs. full, P < 0.001; LC vs. cue, P < 0.001; LC vs. stimulation, P < 0.001; LC vs. lick, P < 0.001. The comparisons between the full model and all other single-predictor-out models are not different. **(d)** Comparisons of the absolute firing rate difference between sessions within the same unit and between sessions across different units. ΔFiring rate: Intra vs. cross, 0.51 (0.17, 0.93) vs. 0.85 (0.31, 2.86) spikes/s, P < 0.001. **(e)** The relationship between model generalization and firing rate difference between sessions from the putatively same unit (intra-neuron model). PCC: Pearson correlation coefficient. **(f)** Same as in (e), but for the cross-neuron model (between sessions from two putatively different units).

We next explored which regressor accounts for the poorer model generalization across different neurons. We quantified the reduction in model generalization between intra-neuron and cross-neuron models (ΔR²) by performing the single-predictor and single-predictor-out analyses described above. Incorporating LC spikes led to the largest ΔR^2^ among all single-predictor models (**Fig. 4b**), and removing LC spikes led to the greatest reduction in ΔR^2^ among all single-predictor-out models (**Fig. 4c**). These results suggest that the regressor of LC spiking is the primary determinant of the poorer model generalization across different neurons.

Taken together, these findings indicate that neuron-specific differences in the LC spiking regressor primarily accounts for the differences in model generalization. We then sought to identify the physiological properties of LC neurons underlying this effect. Recent literature revealed heterogeneous firing rates among LC neurons^38,41,42,44^. Consistent with these reports, we found that while the session-averaged firing rate of most LC units was below 2 Hz, a subset exhibited higher firing rate (**Supp. Fig. 2a**). Importantly, differences in firing rate (ΔFiring rate) between recording sessions from the same neuron were smaller than ΔFiring rate between recording sessions from different neurons (**Fig. 4d, Supp. Fig. 2b, c**. ΔFiring rate: Intra vs. cross, 0.51 (0.17, 0.93) vs. 0.85 (0.31, 2.86) spikes/s, P < 0.001). Furthermore, model generalization exhibited a strong negative correlation with ΔFiring rate in both the intra-neuron and cross-neuron analyses (**Fig. 4e, f**), such that greater firing rate differences between sessions were associated with poorer model generalization. Together, firing rate differences may account for the neuron-specific effects on model generalization.

### Firing rate normalization equalizes model generalization in predicting pupil dynamics

If greater firing rate differences are responsible for the poorer model generalization across different LC neurons, matching this variable should eliminate the difference in model generalization. To test this hypothesis, we normalized firing rate difference using two complementary methods: 1) excluding session pairs with ΔFiring rate > 2 Hz (based on the bimodal-like distribution of firing rate difference, **Supp. Fig. 2b, c**), or 2) excluding LC units with session-averaged firing rate > 2 Hz. Both approaches effectively matched ΔFiring rate and produced similar outcomes, and here we report the results from Method 1.

After firing rate normalization (**Fig. 5a**), the cross-neuron generalization improved and became comparable to intra-neuron generalization (R^2^: Intra vs. cross, 0.10 (-0.02, 0.26) vs. 0.07 (-0.15, 0.25), P = 0.17, **Fig. 5b**; fraction of generalizations with R^2^ > 0, 76.8% vs. 76.7%, P = 0.99), supporting our hypothesis that matching firing rate differences eliminates the difference in model generalization.

**Figure 5.**
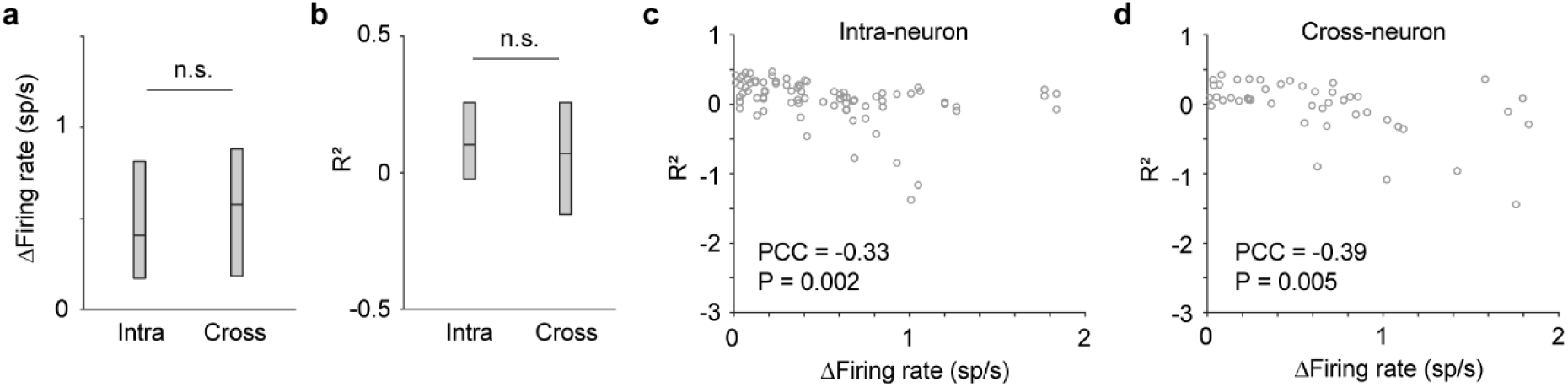
Firing rate normalization equalizes model generalization. **(a)** Comparisons of firing rate difference between sessions within the same unit and between sessions across different units, after removing session pairs with larger than 2 Hz firing rate difference. ΔFiring rate: Intra vs. cross, 0.41 (0.17, 0.81) vs. 0.57 (0.18, 0.88) spikes/s, P = 0.38. **(b)** Comparisons of model generalization between intra-neuron and cross-neuron models, after removing session pairs with larger than 2 Hz firing rate difference. R^2^: Intra vs. cross, 0.10 (-0.02, 0.26) vs. 0.07 (-0.15, 0.25), P = 0.17. **(c)** The relationship between model generalization and firing rate difference between sessions from the putatively same unit (intra-neuron model), after normalizing firing rate difference. PCC: Pearson correlation coefficient. **(d)** Same as in (c), but for the cross-neuron model (between sessions from two putatively different units).

### Firing rate differences consistently influence model generalization

Firing-rate normalization eliminated the difference in model generalization between intra-neuron and cross-neuron analyses. We next asked whether the residual session-to-session fluctuations in firing rate continued to affect model generalization, irrespective of whether predictions were made within the same neuron or across different neurons.

We found that model generalization remained negatively correlated with firing rate difference (ΔFiring rate) between training and testing sessions in both the intra-neuron and cross-neuron analyses (**Fig. 5c, d**), such that larger ΔFiring rate was associated with poorer model generalization. These findings indicate that session-to-session fluctuations in LC firing rate continue to influence the ability of regression models to generalize pupil dynamics, regardless of whether those fluctuations occur within the same neuron or between different neurons.

### LC firing rate explains the variability in model performance

Having established that firing rate differences affect model generalization in predicting pupil dynamics both across neurons and across sessions, we asked whether LC firing rate also influences model performance in explaining pupil dilations within individual recording sessions. We found that the R^2^ of the session-specific regression model exhibited a non-linear, inverted-U like relationship with the corresponding session-averaged LC firing rate, peaking between 2 and 4 Hz (**Fig. 6**). Importantly, although individual pupil dilation events were used to estimate the regression model for each session, the relationship in Fig. 6 is a session-level analysis, with each point representing one recording session. Both the rising edge and the falling edge exhibited strong linear relationships with firing rate (rising edge: PCC = 0.68, P < 0.001; falling edge: PCC = -0.79, P = 0.019). Similar trends were present in the single-predictor model incorporating LC spikes (**Supp. Fig. 3a**).

**Figure 6.**
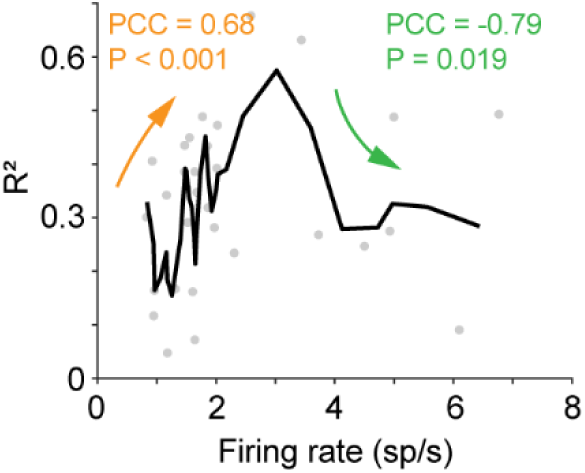
A nonlinear, inverted-U like function between firing rate and model performance. The relationship between model performance and the corresponding session-averaged LC firing rate (gray dot). Pearson correlation coefficient was calculated based on the moving-averaged (6-point moving window) rising and falling edges.

Because relatively few recording sessions distributed along the falling edge, we increased sample size by randomly partitioning each recording session into multiple shorter segments (Methods). While the rising edge maintained a strong linearity (PCC = 0.74, P < 0.001), the linear trend on the falling edge was strengthened (PCC = -0.85, P = 0.004, **Supp. Fig. 3b**). Together with model generalization analyses, these findings identify LC firing rate as a major determinant of how reliably LC activity predicts pupil dynamics, providing a physiological explanation for the variability in the pupil-LC relationship.

## Discussion

In this study, we addressed two key questions: What is the relative contribution of LC activity compared with other task-related variables to moment-to-moment pupil dilations, and what physiological factors determine the variability in the pupil-LC relationship? We trained mice to perform a tactile discrimination task while simultaneously recording pupil responses and spiking activity from optogenetically tagged single LC-NE neurons. We found that LC spiking made the largest unique contribution to pupil dynamics among the examined variables. This finding supports the view that pupil dynamics provide a meaningful readout of LC activity even though they are influenced by multiple behavioral and physiological processes. We then showed that the identity of individual LC neurons primarily accounts for the variability in how well LC activity explains pupil dynamics. We further demonstrate that firing rate is a major physiological determinant of this variability. Together, these findings identify neuronal identity and firing rate as key determinants of how reliably LC activity predicts pupil dynamics, providing new mechanistic insight into the relationship between LC activity and pupil dilation. Our findings have practical implications for studies using pupillometry as a proxy for LC activity, particularly when comparing behavioral states, experimental conditions, and disease models associated with different levels of LC activity.

Our previous work established that the pupil-LC relationship is dynamic rather than stationary by quantifying the linear correlation between event-averaged LC spiking and pupil responses^17^. In contrast, the present study examines a different aspect of this relationship: how reliably LC activity explains individual pupil dilation events. By modeling moment-to-moment pupil dynamics with multivariate regression, we quantified the fraction of variance in pupil dilations explained by LC activity and task-related variables. These two approaches therefore measure distinct properties of the pupil-LC relationship. The event-averaged correlation primarily measures the average coupling between LC responses and pupil dilation, whereas the regression R² reflects how consistently and reliably LC activity explains moment-to-moment pupil fluctuations.

Crucially, the nonlinear dependence of regression R² on LC firing rate (**Fig. 6**) does not imply that the average pupil-LC coupling itself is nonlinear. Instead, it indicates that the consistency/reliability with which LC activity explains pupil dilation events depend on firing rate in a nonlinear manner. If the average LC response and average pupil response maintain the same linear relationship but moment-to-moment variability increases, the average event-based correlation would remain largely unchanged whereas regression R² decreases. Conversely, changes in the average pupil-LC correlation can occur without substantial changes in R². Thus, the present findings complement our previous observations by quantifying the reliability, rather than average strength of the pupil-LC relationship.

An important implication of our findings is that variability in the pupil-LC relationship should not be treated simply as experimental noise. Our results strongly suggest that a substantial component of this variability can be attributed to differences in neuronal identity and firing rate. Accounting for this difference improved the generalization of the pupil-LC relationship across neurons, indicating that the variability in this relationship reflects an underlying physiological substrate rather than purely stochastic fluctuations.

The nonlinear, inverted-U like relationship between LC firing rate and how reliably LC activity explains pupil dynamics adds to the literature describing nonlinear effects of arousal on brain function and behavior. Previous studies have reported inverted-U relationships between pupil-linked arousal and perceptual or cognitive performance (e.g.,^45–49^). Our findings reveal a distinct relationship. Rather than linking pupil dynamics to behavioral performance, we show that LC firing rate shapes the predictability of pupil dynamics in a nonlinear manner. Thus, our results extend existing theories by demonstrating that nonlinear relationships associated with LC functions are not confined to behavioral performance, but also to how reliably LC activity predicts pupil dynamics. Whether these nonlinear relationships share common physiological mechanisms remains an important question for future studies.

Pupil dynamics have been linked to other behavioral and physiological variables that were not quantified in our study, such as uninstructed movements^37,50,51^, and activity from other modulatory systems (i.e., 5-HT, ACh, orexin^52–54^, and perhaps dopamine^55^). These signals will likely account for a substantial fraction of the unexplained variance in our regression analyses. Comprehensive measurements of these parameters will further dissect the contributions of different modulatory signals to pupil fluctuations for a better interpretation of the neural substrates of pupil size changes.

Heterogeneous firing rate of LC neurons may arise from multiple sources. For one, it may reflect differences in intrinsic electrophysiological properties among individual neurons (e.g., ^38,42^). For another, the same LC neuron may emit different spiking patterns in state-dependent ways^26,56,57^. Importantly, we identify firing rate measured over individual recording sessions as a key modulator of the variability in the pupil-LC relationship, regardless of the origin of this heterogeneity. The mechanisms by which firing rate influences the pupil-LC relationship, however, remain unclear. It is possible that different firing rates correspond to different behavioral states in which additional neural or autonomic pathways contribute to pupil dynamics.

One limitation of the current study is that the longitudinal tracking analysis was based on a modest sample of seven LC units, largely because our recording approach typically yielded a single optogenetically identified LC unit per session. This limited our ability to track multiple LC neurons simultaneously and examine how interactions among distinct neurons within the same animal contribute to pupil dynamics. Nevertheless, we used stringent tracking criteria to maximize the confidence in determining neuronal identity. In particular, waveform similarity had to exceed the 99.5^th^ percentile of a reference distribution, reducing the likelihood of false positive identification. Importantly, our conclusions do not solely rely on longitudinal tracking. The role of firing rate in predicting pupil dynamics, including the nonlinear, inverted-U, was supported by analyzing the broader dataset of recording sessions.

Beyond the biological findings, our study also provides a methodological advance by establishing a statistically validated approach for longitudinally tracking individual LC neurons across recording sessions. This approach enables repeated measurements of single-unit functions over time and should facilitate future studies examining how neuromodulatory neurons contribute to behavior and brain states on both short and long timescales. More broadly, these insights may also inform translational research, given the increasing use of pupillometry as a biomarker for psychiatric and neurological disorders^13,16^.

## Methods

### Animals

All procedures were performed in accordance with protocols approved by UC Riverside Animal Care and Use Committee (AUP 20220030). Mice were DBH-Cre (B6.FVB(Cg)-Tg(Dbh-cre) KH212Gsat/Mmucd, 036778-UCD, MMRRC); Ai32 (RCL-ChR2(H134R)/EYFP, 024109, JAX), singly housed in a vivarium with a reversed light-dark cycle (12 hr/12 hr). Procedures for headpost and custom optrode microdrive implants have been described in detail previously^6,25^. Briefly, 8–12-week-old male and female mice were implanted with titanium headposts, leaving a window open above the left cerebellum for subsequent tetrode implants. Custom tetrode microdrives were made with eight tetrode wires surrounding an optic fiber (0.39 NA, 200 um core) to make extracellular recordings from opto-tagged LC neurons. The microdrive was implanted targeting the left LC. Mice were then allowed to recover for at least 72 hours before beginning water restriction and behavior training. Once mice reached the trained performance threshold (65%, block 2), the microdrive was advanced at regular intervals (75 um/day) towards LC. LC neurons were identified by optogenetic tagging (< 10 ms latency), tail pinch response, and post-hoc lesions. LC single units were extracted using MClust (Redish, 2014), along with synchronous recording of the left pupil. From each recording, we also sorted a non-tagged unit from a different tetrode channel with no apparent response to optogenetic stimulation. At the conclusion of all experiments, electrolytic lesions were made and brains perfused with PBS, followed by 4% PFA. The brains were post-fixed in 4% PFA overnight, then cut into 100 um coronal sections and stained with anti-Tyrosine Hydroxylase (TH) antibody (Thermo-fisher OPA1-04050) and anti-EGFP antibody (Thermo-fisher A-11039).

### Behavior

Mice were water restricted to 1mL/day for at least seven days prior to behavior training. Behavior tasks were controlled via custom-based Arduino hardware and software and acquired in WaveSurfer (https://www.janelia.org/open-science/wavesurfer), and one behavior session was performed per day. Mice were trained to a modified version of the Go/NoGo single-whisker detection task described previously^26,27^. In brief, mice reported whether they perceived a brief deflection (0.2-s, 25-Hz sinusoidal deflection) to either the right or the left C2 whisker by licking a water port during a 1-s response window. On Go trials, stimulation of the target whisker was delivered. On NoGo trials, identical stimulation on the contralateral nontarget whisker was delivered (e.g., Left – Go, Right – NoGo, or Right – Go, Left - NoGo). Mice readily learned this task within 7-10 days (>75% overall performance).

A 0.1-s auditory cue (8 kHz, ∼80 dB SPL) signaled the start of each trial, followed by a 1.5-s delay before whisker stimulation. If mice licked in this delay window, the trial was aborted and the next trial began after a 10 second timeout. Ambient white noise (cut off at 40 kHz, ∼80 dB SPL) was played continuously to mask any potential cues that can be associated with the task. On Go trials, mice were expected to report the presence of Go stimulus by licking the water port within a 1-s window immediately following stimulus cessation. Correct responses to Go stimulus presentation were qualified as ‘hit’ trials and rewarded with a water drop (∼5uL). Withholding licking to Go stimulus were qualified as ‘miss’ trials. Withholding licking to NoGo stimulus was unrewarded and qualified as ‘correct rejection’. Licking to NoGo stimulus were qualified as ‘false alarm’ and punished with a 5-s timeout. If the mouse licked again within the timeout period but at least 1-s after the initial response, there was a subsequent 5-s punishment, with up to three consecutive timeouts allowed per trial.

Video of the left pupil (ipsilateral to LC recording) was acquired at 20 Hz using a Basler acA1300-200um camera and Pylon software. Electrophysiology, pupil tracking and behavioral control were synchronized via a common TTL pulse train.

### Data analysis

Detecting pupil dilation events: Following previous work^5,17^, we estimated pupil slopes (pupil derivatives) every 200 ms, and defined a pupil dilation event as the maximum pupil size between sequential positive zero-crossings of the slopes. For each dilation event, the value of each regressor was quantified in a -4 to 0 s window from the event: LC spiking activity was quantified as the number of spikes within the window; auditory cue and whisker stimulation were quantified as binary events within the window (cue: presence – 1, absence – 0; whisker stimulation: Go – 1, NoGo – 0); licking activity was quantified as the number of licks within the window. This time window was chosen based on the delay of pupil responses to these events in prior work (e.g., ^6,17^). Using different proximal windows did not affect the results (e.g., -4 to -1 s).

Peri-event time histogram: Whenever possible, we aligned neural activity and pupil responses to temporally isolated task events (**Fig. 1f, g**). This approach was aimed at minimizing possible contamination in the pupil responses when these events occurred closely in time. Temporally isolated licking events were defined as licks with no auditory tone, whisker stimulation or other licking events occurring within ±4 s. Temporally isolated auditory tones were defined as tones with no whisker stimulation or licking within ±4 s. Because of the task design, however, whisker stimulation always followed the auditory tone, although it could occur without licking. Thus, temporally isolated whisker stimulations were defined as stimulations with no licking within ±4 s. As a result, pupil responses aligned to whisker stimulation (**Fig. 1g**) exhibited two peaks: the first reflected the preceding auditory tone, whereas the second corresponded to whisker stimulation.

Regression model: We conducted multivariate regression analyses (MATLAB function ‘fitglm’) on the amplitude of pupil dilation events. Regression models were fit independently for each recording session. Thus, each recording session yielded one goodness-of-fit value (R², model performance). The full model includes regressors of all measured variables, namely LC spiking, auditory cue, whisker stimulation, and licking that were previously defined (under ‘Detecting pupil dilation events’). The single-predictor model includes one of these regressors, while the single-predictor-out model removes one regressor from the full model.

To test the generalization of using LC activity to predict pupil response across neurons/sessions, we first conducted the regression analysis on one session of a unit, and then use the model fit to estimate the pupil responses based on another session’s regressors (MATLAB function ‘predict’). Each generalization yielded one goodness-of-fit value (R², model generalization). In the intra-neuron generalization, the other session was randomly selected from the same tracked unit. In the cross-neuron generalization, the other session was randomly selected from a putatively distinct tracked unit. Data from Fig. 4 and Fig. 5 are from one randomization. All results are robust to repeated bootstraps.

To increase sample size, in Supp. Fig. 3b we randomly partitioned each recording session into 3 segments, with each segment of 30% length of the original recording.

### Statistics

Data were reported as median (interquartile range) unless otherwise noted. We did not use statistical methods to predetermine sample sizes. Sample sizes are similar to those reported in the field. Statistical tests were two-tailed Wilcoxon signed rank (paired) or rank sum (unpaired) unless otherwise noted.

## Author contributions

HY planned the project. MM, MN and HY analyzed data, with assistance from SHY and MMR. MM and HY wrote the manuscript with input from all authors.

## Acknowledgements

We thank Edward Zagha and Natalie Zlebnik for commenting on the manuscript. HY was supported by NIH grants (R01NS107355, R01NS112200).

## Data availability

Data are available from the corresponding author upon request.

## Code availability

MATLAB scripts used to analyze the data are available from the corresponding author upon request.

---

**Supp. Fig. 1.**
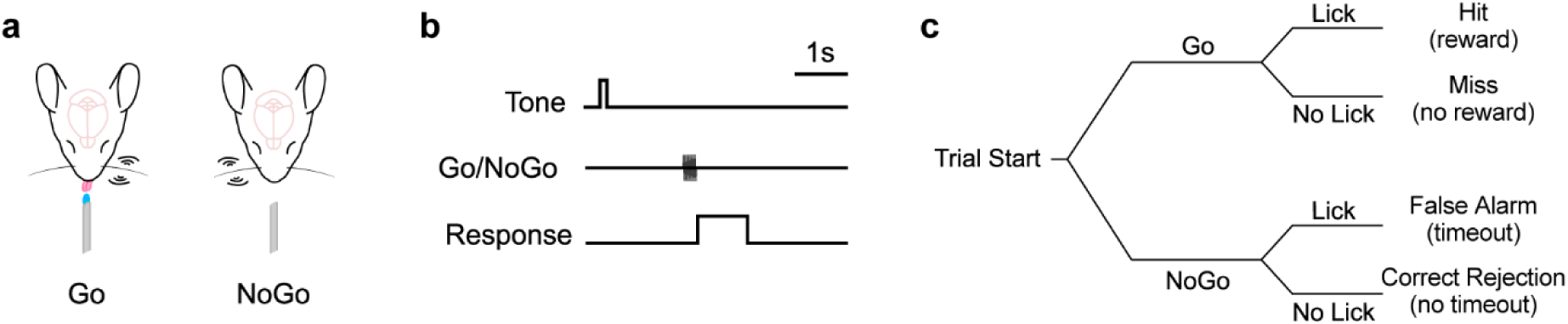
Schematic of the bilateral tactile discrimination task in head-fixed mice **(a)**, with illustrations of trial structure **(b)** and trial types **(c)**.

**Supp. Fig. 2.**
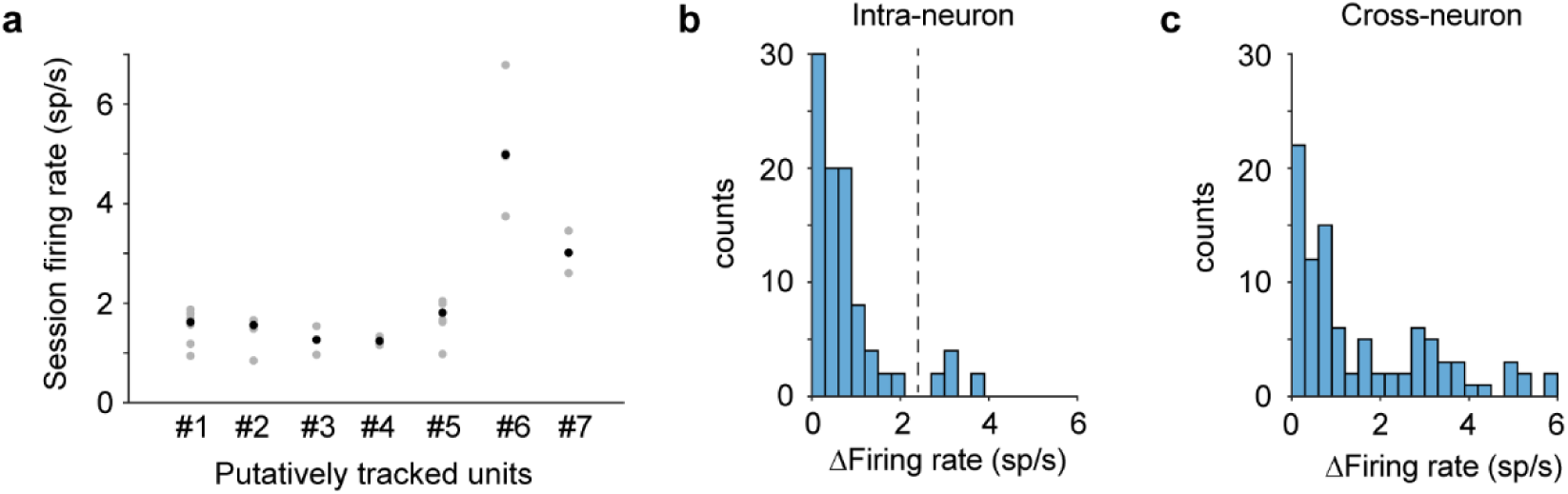
**(a)** Average firing rate for the 7 putatively tracked LC neurons. Gray dot: session-averaged firing rate. Black dot: median across sessions. **(b)** The distribution of between-session firing rate differences in the intra-neuron analysis. **(c)** The distribution of between-session firing rate differences in the cross-neuron analysis.

**Supp. Fig. 3.**
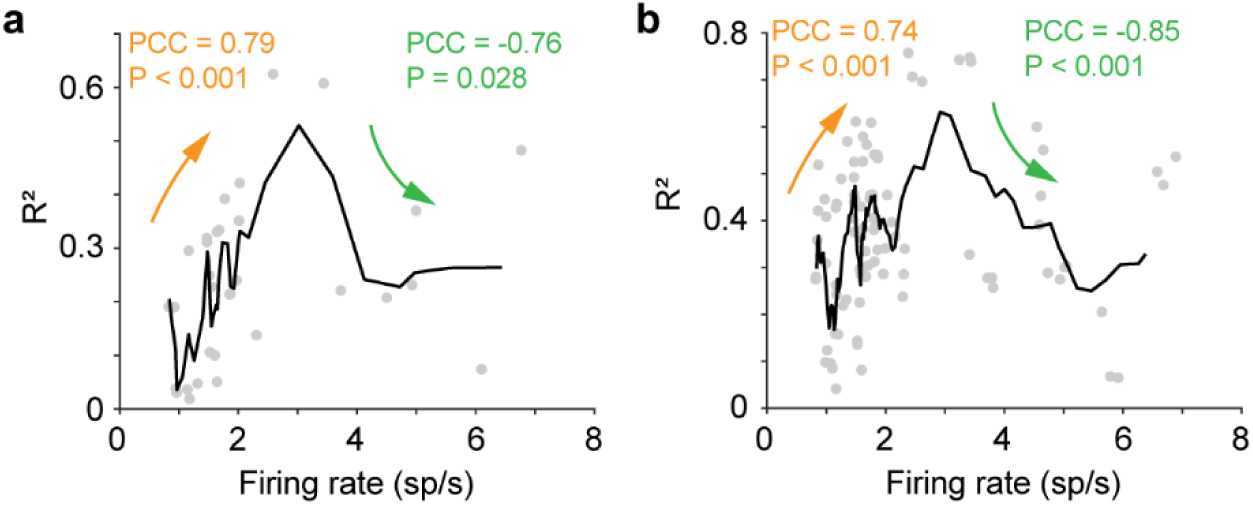
**(a)** The relationship between single-predictor model (LC spiking) performance and session-averaged LC firing rate (gray dot). **(b)** The same data as shown in Fig. 6, but with segmentation to increase sample size to test robustness of the relationship.

